# Kappa opioid receptor knockdown in CeA alters binge drinking and calcium dynamics in a cell-type-dependent manner

**DOI:** 10.64898/2026.12.29.777354

**Authors:** Jobe L. Ritchie, Samantha N. Machinski, Chloe J. Gallagher, Kristi M. Boyt, Larry S. Zweifel, Thomas L. Kash, Alison V. Roland

## Abstract

The central amygdala (CeA) is critical for regulating stress, anxiety, and alcohol-related behaviors. The kappa opioid receptor (KOR, encoded by *Oprk1*), is a protein involved in stress and reward pathways that binds the endogenous opioid dynorphin, both of which are expressed in the CeA. CeA dynorphin expression is increased in models of alcohol dependence and stress-escalated alcohol consumption, and KOR antagonism reduces drinking in these models. Consistent with this, CeA KOR deletion reduces voluntary drinking. Importantly, KOR is expressed on CeA projections to the bed nucleus of the stria terminalis (BNST), another region implicated in alcohol consumption, where it presynaptically inhibits GABAergic inputs to the BNST. How CeA KOR dynamically regulates the CeA-BNST circuit to regulate behavior is unclear. In this study, we first used a CRISPR vector to delete *Oprk1* pan-neuronally from the CeA (CeA^KORKO^). Consistent with prior studies, CeA^KORKO^ reduced binge alcohol consumption in a 3-week drinking-in-the-dark (DiD) paradigm in male mice. We next restricted *oprk1-KO* to vgat-expressing CeA cells (CeA-vgat^KORKO^) to reduce off-target effects. This manipulation had the opposite effect in males, increasing EtOH consumption, with no effect in females. To better understand how CeA-vgat^KORKO^ affects BNST-CeA dynamics, we combined CeA-vgat^KORKO^ with multi-site fiber photometry in the BNST and CeA using the genetically encoded calcium sensor GCaMP8f. Calcium dynamics in CeA-vgat^KORKO^ mice were blunted in BNST during consummatory behaviors and in CeA during approach and avoidance behaviors. Collectively, these results provide insight into how KOR regulates CeA-BNST circuitry during avoidance behavior and binge-like EtOH drinking.

**Highlights:**

- Deletion of KOR from the CeA using a dual virus CRISPR based approach replicates previous work using a floxed KOR mouse line
- Deletion of KOR from CeA vGAT neurons blunts calcium dynamics in the BNST during consummatory behaviors and in the CeA during approach and avoidance behaviors
- Deletion of KOR from CeA vGAT neurons increases alcohol consumption in male mice

## Introduction

A large body of research implicates the kappa opioid receptor (KOR) and its endogenous ligand dynorphin in alcohol consumption and dependence. In humans, genetic polymorphisms in the genes encoding KOR and dynorphin, *Oprk1* and *Pdyn*, respectively, are associated with alcohol dependence, negative affect,^1^ and alcohol craving during negative affective states^2^ in individuals with alcohol use disorder (AUD). Administration of systemic KOR agonists produces dysphoria in humans^3^, leading to the hypothesis that KOR promotes drinking through negative reinforcement mechanisms^4^. In rodents, systemic administration of KOR antagonists reduces alcohol consumption across models that have high levels of intake^5,6^.

The extended amygdala appears to be a key locus for the effects of KOR and dynorphin modulation on alcohol drinking ^7^. Two components of the extended amygdala, the central nucleus of the amygdala (CeA) and bed nucleus of the stria terminalis (BNST), are reciprocally connected structures with key roles in driving alcohol consumption and regulating affective behaviors^8–11^. Both regions express *Oprk1* and *Pdyn* at relatively high levels. Intra-CeA infusion of the KOR antagonist norBNI reduces drinking in alcohol-dependent mice and rats ^6,12^. In the BNST, KOR antagonism reduces alcohol drinking in mice^13^, and in rats intra-BNST KOR antagonism attenuates escalated self-administration and negative affect during withdrawal^14^. In keeping with this, our recent work found that dynorphin neurons in both the CeA and the BNST respond acutely to the consumption of alcohol^15^. Prior work from our lab using a virally-mediated KOR knockdown demonstrated that conditional deletion of KOR from the CeA results in a male-specific reduction in binge-like alcohol drinking, but did not attenuate the increased anxiety-like behavior following alcohol consumption^16^. However, there were some potential technical limitations of our approach. Viral delivery of Cre under the calcium calmodulin kinase II (CAMKII) promoter, which may have limited expression to a subpopulation of CeA neurons, and viral diffusion extended beyond CeA into the adjacent basal amygdala, potentially driving off-target effects. In the present study, we leveraged an AAV construct expressing CRISPR/Cas9 targeting *Oprk1* to address these limitations. This approach allows us to combine region- and cell-type-specific KOR deletion with assessment of cell-type-specific activity dynamics using cre-dependent calcium biosensors and fiber photometry.

## Methods

### Subjects

Adult male and female vGat-Cre (17 male, 22 female) and C57BL/6J (20 males) mice were used for all experiments and were maintained on a reverse light/dark cycle (12/12, lights on at 7am). Mice were bred in house and group-housed prior to drinking experiments, which necessitate single housing. Ad libitum food and water were provided unless otherwise noted. All procedures were approved by the Institutional Animal Care and Use Committee of the University of North Carolina at Chapel Hill and performed in accordance with the National Institute of Health’s Guide for the Care and Use of Laboratory Animals.

### Viral production

AAVs were generated and purified as previously described^17^. Viral titers were determined by digital PCR using Quant Studio (Applied Biosystems) and used at 1-3x10^12 particles/mL. CRISPR/SaCas9 targeting constructs were generated as described^18^ and mutagenesis efficacy of sg*Oprk1* and nonsense mediated decay of *Oprk1* mRNA was previously validated^19^.

### Surgery

Mice were anesthetized with 4% isoflurane and placed in a stereotaxic frame (Kopf Instruments). For the CRISPR/cas9 validation experiment, Hamilton syringes were used to bilaterally inject into the CeA (ML: 2.8, AP: -1.2, DV: -4.7; coordinates provided in mm relative to bregma) a viral cocktail containing a Cre-expressing GFP reporter virus (AAV9-hSyn-gGFP-Cre) and either Cre-dependent CRISPR Cas9 construct to knockdown *Oprk1* (AAV1-FLEX-Cas9-oprk1) or a control construct (AAV1-FLEX-Cas9-rosa26). For the photometry experiment, Hamilton syringes were used to inject bilaterally into the CeA (ML: 2.8, AP: -1.2, DV: -4.7; coordinates provided in mm relative to bregma) a viral cocktail containing Cre-dependent GCaMP8f (AAV5-hSyn-FLEX-GCaMP8f) and either Cre-dependent CRISPR Cas9 construct to knockdown *Oprk1* (AAV1-FLEX-Cas9-oprk1) or a control construct (AAV1-FLEX-Cas9-rosa26). Additionally, Cre-dependent GCaMP8f was injected unilaterally into the BNST (ML: 0.95, AP: 0.3 DV: -4.3). Optic fiber (Neurophotometrics, CA) implants were then lowered unilaterally into the CeA and BNST and secured with Metabond, with mice counterbalanced for side placement. Mice were provided with carprofen (5 mg/kg, s.c.) for post-operative care and viral constructs were allowed to express for at least 4 weeks prior to the start of experiments. Mice were singly housed beginning at least 7 days prior to testing.

### Elevated plus maze

The elevated plus maze (EPM) assay was conducted on a plus-shaped plexiglass maze measuring 76 cm x 76 cm consisting of two walled arms (closed) and two unwalled arms (open). The maze was illuminated from above by LED strips (open arm lux of 25). Mice were attached to fiber optic patch cables and placed in the center of the apparatus facing the opening of the closed arms and allowed to explore for 10 minutes. The session was recorded on a Logitech webcam. A 70% ethanol solution was used to clean the maze between subjects.

### Novelty suppressed feeding

The novelty-suppressed feeding (NSF) assay was conducted in a plastic open field measuring 51 cm x 51 cm illuminated from above by LED strips (center lux of 400). A highly palatable high-fat diet (HFD) pellet was taped to the center of the arena. HFD was provided to mice on two occasions prior to NSF testing to reduce neophobia, and they were food restricted for 2-3 hours prior to testing to ensure consistent motivation to feed. Mice were attached to fiber optic patch cables and placed in the corner of the apparatus facing the center and allowed to explore for 10 minutes or until the first eating bout. The session was recorded on an overhead Logitech webcam. A 70% ethanol solution was used to clean the arena between subjects.

### Home cage consummatory behavior

Consummatory behaviors were assessed in the home cage across 2 test days. Water bottles were removed 2-3 hours prior to testing. During each test, mice were attached to fiber optic cables and provided tastants in series. On the first day, mice consumed 300 um quinine in water, 10% sucrose in water, and HFD. On the second day, mice consumed 20% alcohol in tap water followed by plain tap water. Each tastant was provided for approximately 5 minutes. Mice lacking sufficient consummatory behavior bouts were tested on a third day.

### Machine learning

Detailed characterization of behavioral measures during the EPM and NSF assays was achieved using a supervised machine learning approach. In brief, per frame keypoints were tracked using computational neural network models generated in DeepLabCut. Keypoint and raw video features were then extracted and combined with human-assigned ground truth behavior labels to train behavior classifiers using random forest machine learning in the Active-learning Behavior Estimation and Labeling pipeline (ABEL; for detailed methods see^20^).

### Fiber Photometry

Fiber photometry recordings were made using previously described methods. Briefly, using a commercially available system from Neurophotometrics, Inc., GCaMP8f signal was recorded from the CeA and BNST simultaneously using a multi-branch patch cord (Doric, Québec, Canada). Alternating pulses of 470 nm and 415 nm light (30 Hz each, 50 μW) were bandpass filtered and focused onto a multi-branch patch cord by a 20x objective. Photometry data was processed using open-source code (TRACY; github.com/JobeRitchie/TRACY-Photometry-Processing-Suite). Traces were z-scored within session. Bout-associated traces were time-locked to start of behavior and normalized to pre-bout baseline. Video recordings were time locked to behavioral events using the open-source software Bonsai. Spikes in calcium transients were quantified using a custom method adapted from published methods. In brief, downward spikes in signal below a 20-second rolling median z-score were inverted and used to calculate a mean absolute deviation of noise at which an estimated false discovery rate of 0.10 was predicted (termed Mirror-FDR). Transients that exceeded that threshold were quantified as calcium transient spikes. The functional linear mixed modeling (FLMM) module in TRACY was used to assess changes in signal across time and bout number. Time windows that reached significance across measures are indicated.

### Binge alcohol consumption

We modeled binge alcohol consumption using the two-bottle choice Drinking in the Dark (DID) paradigm. Mice had access to a 20% (v/v) EtOH solution bottle and a water bottle four days per week, for three weeks. Sessions began three hours into the dark phase of the light/dark cycle and were two hours on Monday-Wednesday, and four hours on Thursday. Bottles were weighed before and after the sessions. Average drip values were calculated within cohort and subtracted from daily drinking volumes. A preference score was calculated by dividing the total volume of EtOH consumed (g/kg) by the total volume of fluid consumed (EtOH + water). After the final four-hour drinking session, ∼10 μL of trunk blood was collected from each animal. These blood samples were centrifuged at 4°C for 10 minutes at 2000 RCF, and blood alcohol concentrations (BAC) were calculated using the Analox AM1 Alcohol Analyzer (Analox Instruments).

### Sucrose and quinine preference

Sucrose and quinine preference were assessed on separate days one week following the final DID session. To test this, mice were provided a bottle containing either 1% sucrose solution or 100 mM quinine in tap water and a bottle containing tap water only for 2h. Bottles were weighed before and after the session. Tastant preference was calculated from the volume of tastant consumed as a percentage of total fluid intake.

### Histology

Mice were anesthetized using tribromoethanol (Avertin, 250 mg/kg, intraperitoneal) and transcardially perfused with 25 mL phosphate buffered saline (PBS) followed by 25 mL 4% paraformaldehyde (PFA) solution. Brains were post fixed for 24 hours in 4% PFA solution and then stored in PBS. Brains were sliced into 40 μM sections on a vibratome, mounted onto SuperFrost plus slides, and coverslipped using mounting medium containing DAPI. Virus and fiber placement in target structures was validated from confocal images (Discover Echo Inc., San Diego, CA, USA).

### Fluorescence in situ hybridization

To validate *Oprk1* knockdown, mice were anesthetized with isoflurane, rapidly decapitated, and brains collected and immediately frozen on dry ice and stored in at -80°C. Coronal sections (12 μm) containing the CeA were obtained using a Leica CM3050 S cryostat (Leica Microsystems, Wetzlar, Germany), mounted onto Super-frost Plus slides (Fisher Scientific, Hampton, NH), and stored at −80°C until processing. RNAscope was performed according to the manufacturer’s instructions (Advanced Cell Diagnostics, Newark, CA). To fluorescently label *Oprk1* and *GFP* mRNA in the CeA, slices were preprocessed with 4% PFA and protease reagent and then incubated with target probes for mouse *Oprk1* and *GFP*. Target mRNAs were fluorescently labeled using probes corresponding to the 488 and 647 channels, respectively (Advanced Cell Diagnostics, Newark, CA). Processed slides were coverslipped using Pro-Long Gold Antifade Mountant with DAPI.

### Confocal microscopy

Images were acquired using a Zeiss 800 upright confocal microscope (Hooker Imaging Core, UNC-Chapel Hill). Viral targeting of CeA was confirmed by visualization of *GFP* expression. To quantify *Oprk1* knockdown, tiled, serial z-stack images were obtained using a 20x objective with 2 μm optical slice thickness. Mean *Oprk1* fluorescence intensity in the CeA was quantified using qPATH.

### Statistical analysis

Mice with virus or fiber placement outside of the target structure were excluded from analysis (n = 12). Fiber photometry and behavior endpoints were analysed using two- or three-way analysis of variance (ANOVA) with sex and virus (Rosa, Cas9) as between-subjects factors and time, solution, or zone of apparatus as the within-subjects factors, where appropriate. Significant effects were followed up using Sidak’s post-hoc tests. Photometry data with multiple bouts were averaged within subject prior to statistical analysis unless otherwise stated.

## Results

### Pan-neuronal Oprk1-KO in CeA blunts binge EtOH drinking

We first sought to validate the efficacy of a CRISPR/cas9 approach to delete KOR from the CeA (CeA^KORKO^, Rosa control, CTRL) in male C57BL/6J mice using a pan-neuronal approach targeting the amygdala (Fig. 1A). Mice then underwent 3 weeks of DID followed by validation of knockdown efficacy through fluorescence in situ hybridization. Our analysis of CeA *Oprk1* expression showed that mice with CeA^KORKO^ had a robust reduction in *Oprk1* compared to CTRL mice (Fig. 1b-c; t-test, t_(6.13)_ = 2.53, p = 0.04). In line with our prior work using a CaMKII-driven AAV-Cre approach in floxed Oprk1 mice, CeA^KORKO^ reduced binge EtOH consumption (Fig. 1d; 2-way ANOVA, effect of virus, F_(1,216)_ = 41.88, p < 0.001, effect of day, F_(11,216)_ = 15.46, p < 0.001) and EtOH preference in male mice (Fig. 1e; effect of virus, F_(1,216)_ = 26.44, p < 0.001, effect of day, F_(11,216)_ = 2.07, p = 0.02). We then conducted correlational analysis of *Oprk1* mRNA expression with total EtOH consumption and average EtOH preference. Interestingly, total EtOH and EtOH preference positively correlated with *Oprk1* fluorescence (Fig. 1f-g; total: Pearson correlation, r = 0.54, p = 0.02; Preference: r = 0.21, p = 0.054). These data suggest that pan-neuronal CeA^KORKO^ blunted binge EtOH consumption similar to prior work that used an AAV-Cre driven by a CAMKII promoter.

**Figure 1.**
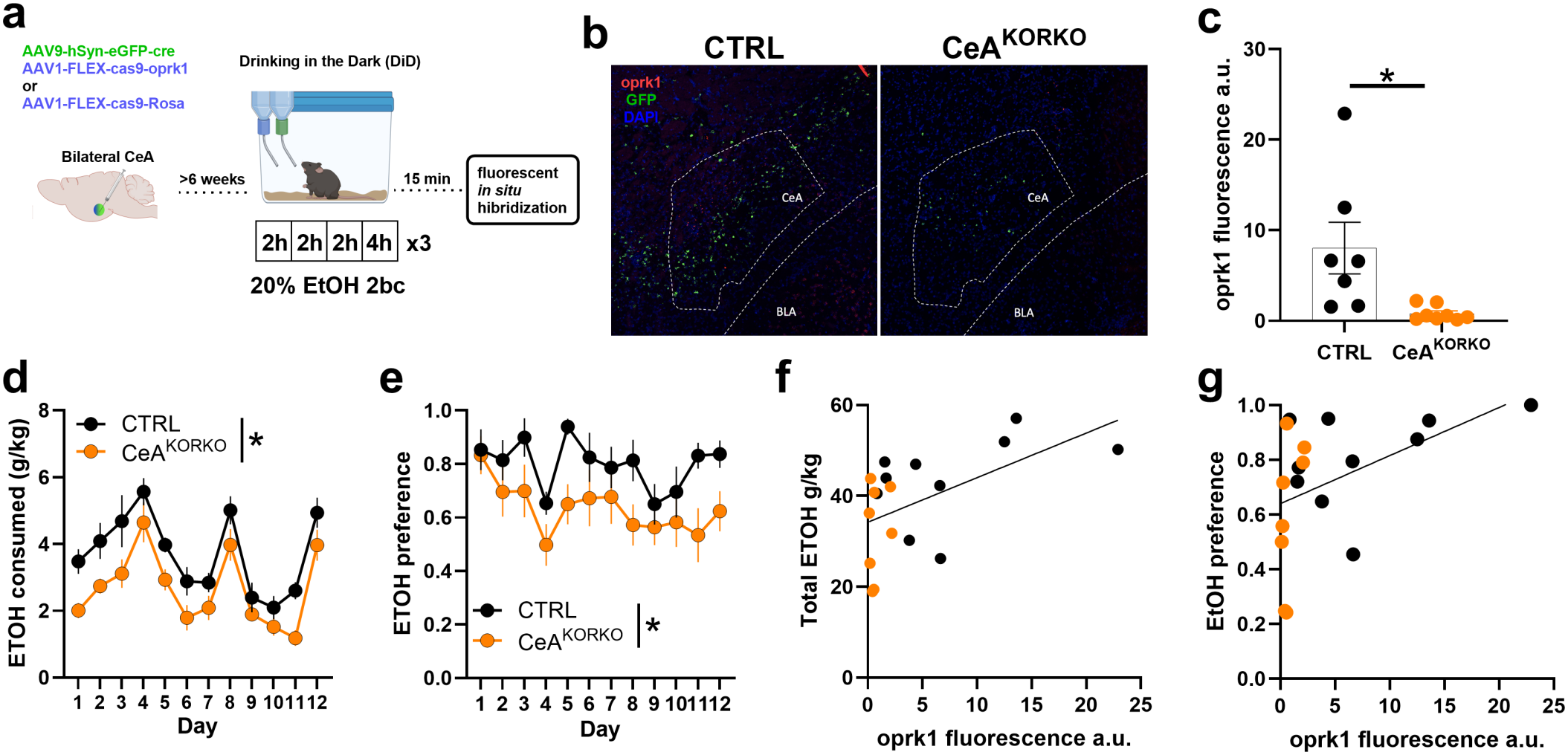
Pan-neuronal oprk1-KO in CeA blunts EtOH intake and preference. (a) Experimental timeline. Male mice (n = 20) received bilateral central nucleus of the amygdala (CeA) infusions of a CRISPR/cas9 construct targeting *Oprk1* (CeA^KORKO^) or rosa as a control (CTRL). After recovery, mice underwent 3 weeks of Drinking in the Dark (DID). Immediately following the last DID session, brain tissue was collected for construct validation using fluorescent in situ hybridization (FISH). (b) Representative confocal microscopy images of FISH labeling of *Oprk1* (red), *GFP* (green), and DAPI (blue) in a CTRL mouse (left) and CeA^KORKO^ mouse (right). (c) Quantification of *Oprk1* fluorescence in the CeA. (d) EtOH consumed per day (g/kg) and (e) EtOH preference across three weeks of DID. (f-g) Correlation of *Oprk1* fluorescence and (f) total EtOH consumption and (g) average EtOH preference. Data shown as mean +/-SEM. *significant effect of virus.

The majority of neurons in the CeA are GABAergic^21^, expressing the vesicular GABA transporter (vgat), with some small populations expressing markers consistent with glutamate neurons^22^. To investigate the role of *Oprk1* in CeA GABA neurons on behavior and dynamics, we used a combinatorial viral and transgenic approach to simultaneously knock down *Oprk1* in vgat neurons of the CeA (CeA-vgat^KORKO^) and record calcium dynamics with fiber photometry in the CeA and BNST (Fig. 2a-b). Further, because AAV injections targeting the CeA can diffuse to the adjacent basolateral amygdala, which expresses KOR in glutamatergic pyramidal neurons^23,24^, this manipulation provides a more refined focus on the role of KOR within the CeA. Mice then underwent a series of behavioral assays followed by three weeks of DID and preference tests for sucrose and quinine.

**Figure 2.**
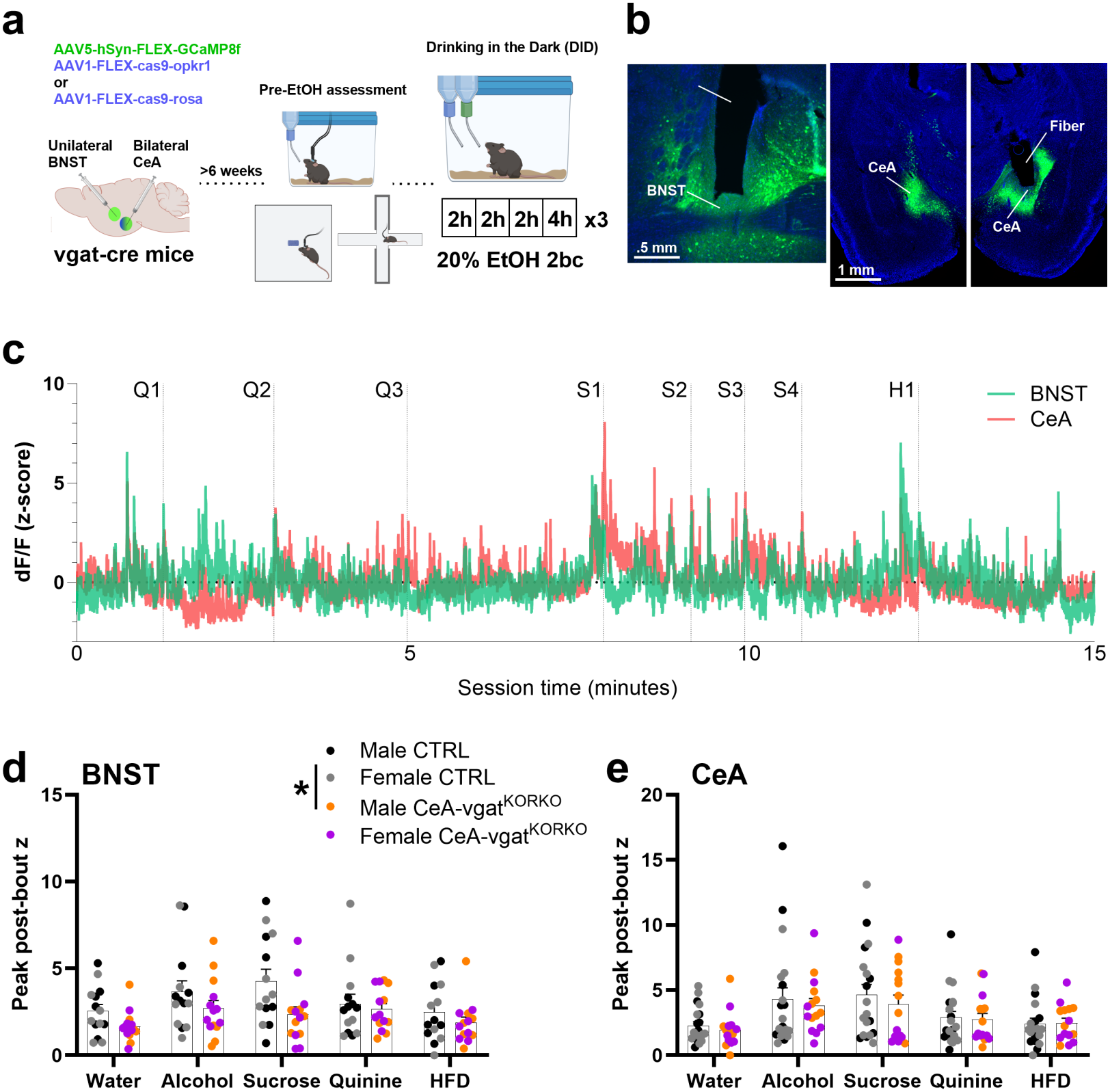
BNST and CeA calcium dynamics in during consummatory behaviors. (a) Experimental timeline. Male and female vgat-Cre mice (17 male, 22 female) received bilateral central nucleus of the amygdala (CeA) infusions of a Cre-dependent CRISPR/cas9 construct targeting *Oprk1* (CeA-vgat^KORKO^ ) or rosa as a control (CTRL) in addition Cre-dependent GCaMP8f with fiber photometry implants in the CeA and bed nucleus of the stria terminalis (BNST). Calcium dynamics were recorded during home cage consummatory behaviors. On day 1 mice had access to 300 uM quinine, 10% sucrose, and high fat diet (HFD). On day 2 mice had access to 20% EtOH and water. (b) Confocal images of GCaMP8f expression and fiber placement in the BNST (left) and CeA (middle, right). (c) Representative traces of BNST and CeA calcium dynamics from day 1 in a male mouse. Initiation of consummatory behaviors are indicated by dotted lines. (d) Peak BNST z-score during the first bout of each consummatory behavior. (e) Peak CeA z-score during the first bout of each consummatory behavior. Data shown as mean +/-SEM. *significant effect of virus.

### CeA-vGAT^KORKO^ blunts BNST calcium response to consummatory behaviors

Prior to starting DID, mice underwent two days of home cage photometry recordings to assess vgat neuron calcium dynamics in response to consummatory behaviors (Fig. 2a). We observed a time-locked increase in calcium signal in vgat-expressing neurons in both the BNST and CeA to all tested solutions and HFD (Fig. 2c, S1a-t). Prior work showed calcium signal decay across bouts in these structures^25^, so here only the first bout for each substance was used for analysis. In the BNST, the peak response to consummatory behaviors was blunted in CeA-vgat^KORKO^ mice relative to control mice, independent of sex (Fig. 2d; 3-way ANOVA, effect of virus, F_(1,22)_ = 7.30, p = 0.01, effect of substance, F_(4,88)_ = 3.40, p = 0.01, Sidak’s post hocs and all other effects p > 0.05). In contrast, CeA-vgat^KORKO^ had no effect on peak calcium response in the CeA (Fig. 2e; 3-way ANOVA, effect of substance, F_(4,112)_ = 7.27, p < 0.001, all other effects p > 0.05). However, the CeA calcium response was higher for drinking EtOH and sucrose than water (Sidak’s post hocs, water vs EtOH and Sucrose, p < 0.05).

### CeA-vgat^KORKO^ blunts CeA vGat neuron calcium transients during EPM

We next evaluated how CeA-vgat^KORKO^ altered behavioral and calcium dynamics during the EPM assay (Fig. 3a), which assesses innate avoidance behavior. We observed that oprk1-KO increased the maximum distance away from the safety of the closed arms mice were willing to travel in the open arm, independent of sex (Fig. 3b; 3-way ANOVA, zone x virus interaction, F_(1,35)_ = 4.42, p = 0.04, Sidak’s post hoc, CTRL max open distance < CeA-vgat^KORKO^ max open distance, p = 0.04, all sex main and interaction effects, p > 0.05). The effect of oprk1-KO on max distance in open arm was not due to locomotor effects, as total distance in the EPM was not altered by treatment (Fig 3c; 2-way ANOVA, all virus and sex main and interaction effects, F < 0.31, p > 0.05). Interestingly, time spent in each zone did not differ between groups (Fig. 3d; 3-way ANOVA, main effect of zone, F_(2,72)_ = 297.36, P < 0.001, all sex and virus main and interaction effects, F < 2.60, p > 0.11) nor did time spent engaging in exploratory behaviors (Fig. S2a; 3-way ANOVA, all sex and virus effects, p > 0.05). Together, this suggests that CeA-vgat^KORKO^ may slightly reduce avoidance behavior without overt effects on behavioral output.

**Figure 3.**
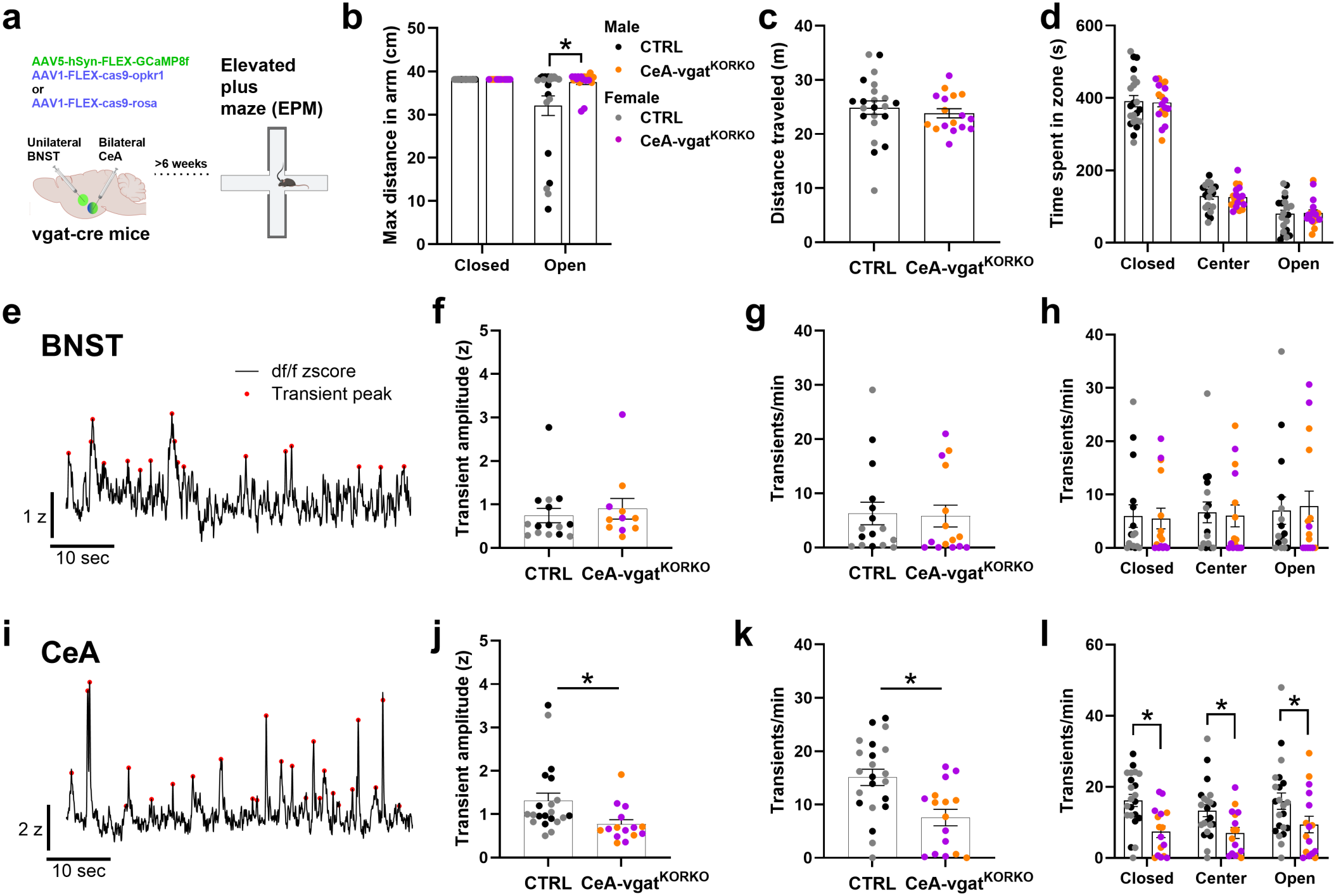
Assessment of avoidance behavior and calcium dynamics on elevated plus maze. **(a)** Experimental timeline. Male and female vgat-Cre mice (17 male, 22 female) received bilateral central nucleus of the amygdala (CeA) infusions of a Cre-dependent CRISPR/cas9 construct targeting *Oprk1* (CeA-vgat^KORKO^ ) or rosa as a control (CTRL) in addition Cre-dependent GCaMP8f with fiber photometry implants in the CeA and bed nucleus of the stria terminalis (BNST). Calcium dynamics and behavior were recorded during 10 minutes of exploring an elevated plus maze (EPM). (b) Maximum distance explored in the closed and open arms of the EPM. (c) Total distance traveled. (d) Cumulative time spent in each zone of the EPM. (e) Representative trace of BNST signal during the EPM with transient detection indicated with red dots. (f) Mean amplitude of detected BNST transients. (g) Frequency of BNST transients. (h) Frequency of BNST transients split by zone in EPM. (i) Representative trace of CeA signal during the EPM with transient detection indicated with red dots. (j) Mean amplitude of detected CeA transients. (k) Frequency of CeA transients. (l) Frequency of CeA transients split by zone in EPM. Data shown as mean +/-SEM. *significant effect of virus.

Analysis of calcium dynamics averaged across the zones of the EPM yielded values of little informative value due to the rapid kinetics of GCaMP8f (Fig. S3b-c). To better assess changes in calcium dynamics across 2D space in the EPM, we opted to quantify the spikes in calcium signal (i.e., transients) plotted against the XY location of the mouse (Fig. S2d). Oprk1-KO had no effect on BNST transient amplitude, frequency, or frequency subdivided by zone of the EPM relative to CTRL mice (Fig. 3e-h; 2- or 3-way ANOVAS, all group and sex main and interaction effects, p > 0.05). However, in the CeA (Fig. 3i), we observed a blunting of calcium transient amplitude in CeA-vgat^KORKO^ mice, independent of sex (Fig. 3j; 2-way ANOVA, effect of virus, F_(1,32)_ = 5.64, p = 0.02, all other effects p > 0.05) in addition to decreased transient frequency in oprk1-KO mice (Fig. 3k; effect of virus, F_(1,34)_ = 11.03, p = 0.002, all other effects p > 0.05). Interestingly, the decrease we observed in transient frequency was consistent across zones of the EPM (Fig. 3l; 3-way ANOVA, effect of virus, F_(1,34)_ = 8.17, p = 0.007, all other effects p > 0.05), suggesting an overall suppression in activity during exposure to the mild innate stressor of the testing environment.

### CeA-vgat^KORKO^ blunts CeA calcium response during approach-avoidance conflict without altering anxiety-like behavior

We next evaluated the impact of CeA-vgat^KORKO^ on performance and dynamics in the novelty-induced suppression of feeding test. We found that CeA-vgat^KORKO^ females showed an increase in duration of sniffing the food at the center of the open field (Fig. 4a-b; 2-way ANOVA, sex x virus interaction, F_(1,33)_ = 6.81, p = 0.01, Female CTRL < Female CeA-vgat^KORKO^, p = 0.007, all other behavior ANOVA effects, p > 0.05). However, the observed difference in sniffing did not correspond to a difference in anxiety-like behavior, as latency to eat showed no effect of CeA-vgat^KORKO^ (Fig. 4c; Mantel-Cox test on eating survival curve, p = 0.99). There were similarly no effects of CeA-vgat^KORKO^ on center entries or distance traveled (Fig. 4d, g; 2-way ANOVAs, all p > 0.05).

**Figure 4.**
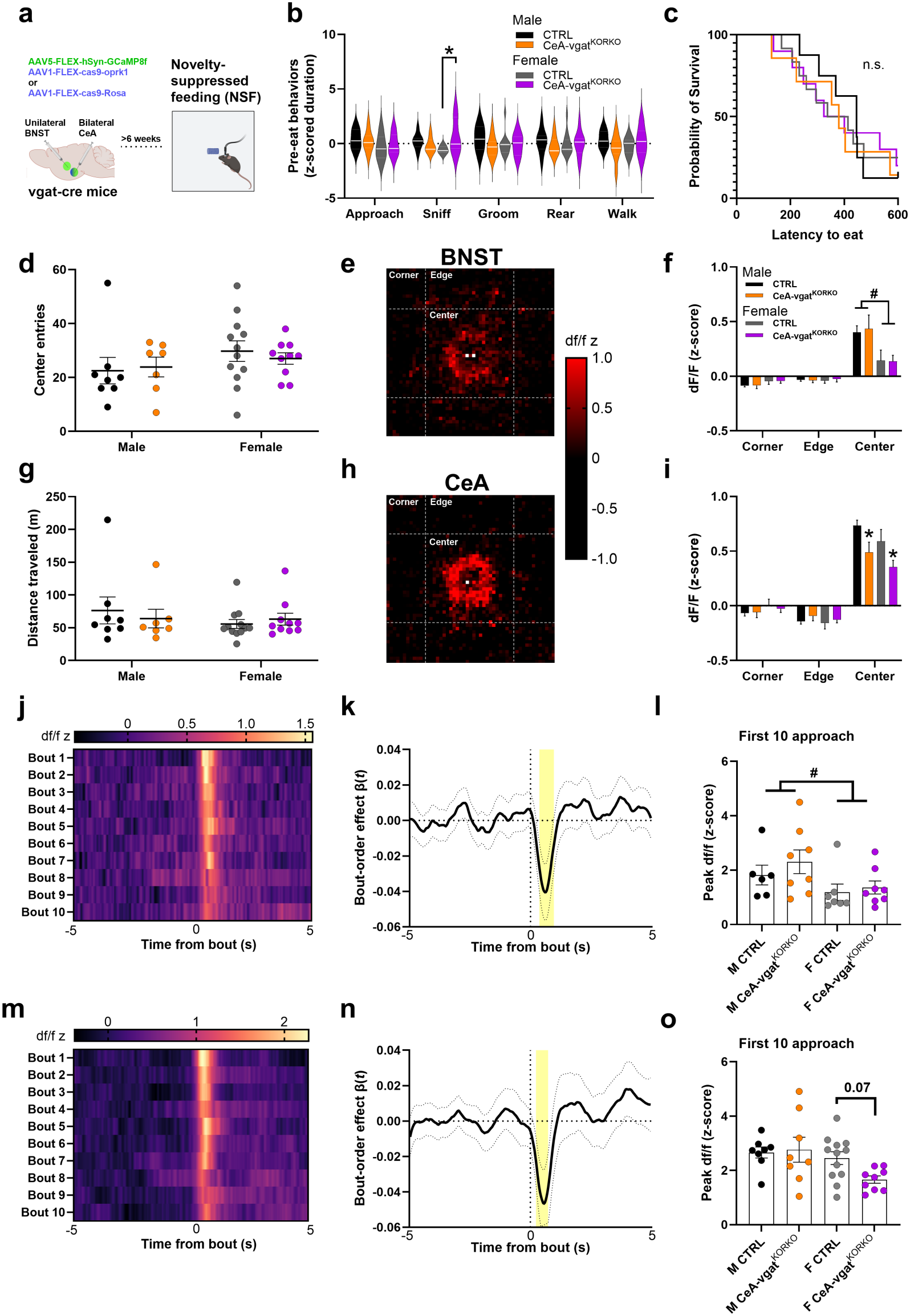
Assessment of approach behavior and calcium dynamics during the novelty-suppressed feeding test. **(a)** Experimental timeline. Male and female vgat-Cre mice (17 male, 22 female) received bilateral central nucleus of the amygdala (CeA) infusions of a Cre-dependent CRISPR/cas9 construct targeting *Oprk1* (CeA-vgat^KORKO^) or rosa as a control (CTRL) in addition to Cre-dependent GCaMP8f with fiber photometry implants in the CeA and bed nucleus of the stria terminalis (BNST). Calcium dynamics and behavior were recorded during 10 minutes of exploring a brightly lit novel open field with a high-fat diet pellet placed at the center (i.e., novelty suppressed feeding, NSF). (b) Quantification of behaviors that occurred prior to eating represented as z-scored duration. (c) Survival probability curve of latency to eat in NSF. (d) Total entries into the center of the arena. (e) 2D representation of average BNST calcium signal with zone definitions indicated by dotted lines. (f) Quantification of BNST calcium signal by zone of the arena. (g) Cumulative distance traveled throughout the test. (h) 2D representation of average CeA calcium signal. (i) Quantification of CeA calcium signal by zone of the arena. (j) Heatmap of BNST calcium signal aligned to initiation of approach behavior ordered by bout number. (k) FLMM assessment of approach bout order effect. Yellow highlight indicates the window of significant change across bouts. (l) Quantification of BNST peak z score during approach bouts. (m) Heatmap of CeA calcium signal aligned to initiation of approach behavior ordered by bout number. (n) FLMM assessment of approach bout order effect. Yellow highlight indicates the window of significant change across bouts. (o) Quantification of CeA peak z score during approach bouts. Data shown as mean +/-SEM. *significant effect of virus. ^#^significant sex effect.

We then assessed average BNST calcium signal across the novel open field and found that females had lower calcium activity in the center zone relative to males, independent of CeA-vgat^KORKO^ (Fig. 4e-f; 3-way ANOVA, sex x zone interaction, F_(2,48)_ = 7.76, p = 0.001, male center > female center, p = 0.005, all virus effects, p > 0.05). In contrast, the average CeA calcium signal in the center zone was blunted in oprk1-KO mice, independent of sex (Fig. 4h-i; 3-way ANOVA, virus x zone interaction, F_(2,62)_ = 6.12, p = 0.004, CTRL center > CeA-vgat^KORKO^ center, p = 0.02, all other sex and virus effects p > 0.05). Given known shifts in calcium dynamics in the BNST and CeA across repeated bouts of behavior, we analyzed potential differences in signal across signal across food approach bouts with functional linear mixed modeling (FLMM). In the BNST, the calcium response to approach decreased across bouts, independent of sex or virus (Fig. 4j-k; FLMM across bout significance window from 0.37-0.80 s). Females did have a lower response calcium response during the first 10 approaches relative to males, mirroring the observed difference in center zone signal (Fig. 4l; 2-way ANOVA, effect of sex, F_(1,25)_ = 5.19, p = 0.03, all other effects p > 0.05). As in BNST, calcium signal in the CeA decayed across bouts, independent of sex or virus (Fig. 4m-n; FLMM across bout significance window from 0.27-0.73 s). However, the peak CeA calcium signal across the first 10 approach bouts showed a trend toward a reduction in oprk1-KO females relative to CTRL females, with no effect in males (Fig. 4o; 2-way ANOVA, sex x virus interaction, F_(1,33)_ = 2.61, p = 0.12, effect of sex, F_(1,33)_ = 5.55, p = 0.03, Sidak’s post hoc, Female CTRL > Female CeA-vgat^KORKO^, p = 0.07).

### CeA-vgat^KORKO^ increases binge drinking in males

We were surprised to find that CeA-vgat^KORKO^ increased EtOH consumption in males relative to controls (Fig. 5b; 2-way ANOVA, effect of virus, F_(1,178)_ = 15.20, p = 0.001, effect of day, F_(11,178)_ = 4.50, p < 0.0001), with no significant difference in EtOH preference (Fig. 5c; All virus effects, p > 0.05). In contrast, oprk1-KO in females had no effect on alcohol consumption or preference (Fig. 5e-f; 2-way ANOVAs, All virus effects, p > 0.05). We found no effect of CeA-vgat^KORKO^ on BEC levels in males or females, possibly due to front-loading in males (Fig. S3a-b). To determine if this effect on alcohol consumption generalized to other liquids, mice received sucrose and quinine preference tests one week following DID (Fig. 5d, g). No effects were observed on preference for either solution (2-way ANOVAs, all p > 0.05). These data suggest that the change in EtOH consumption in males is not due to an overall change in preference for rewarding or aversive tastants.

**Figure 5.**
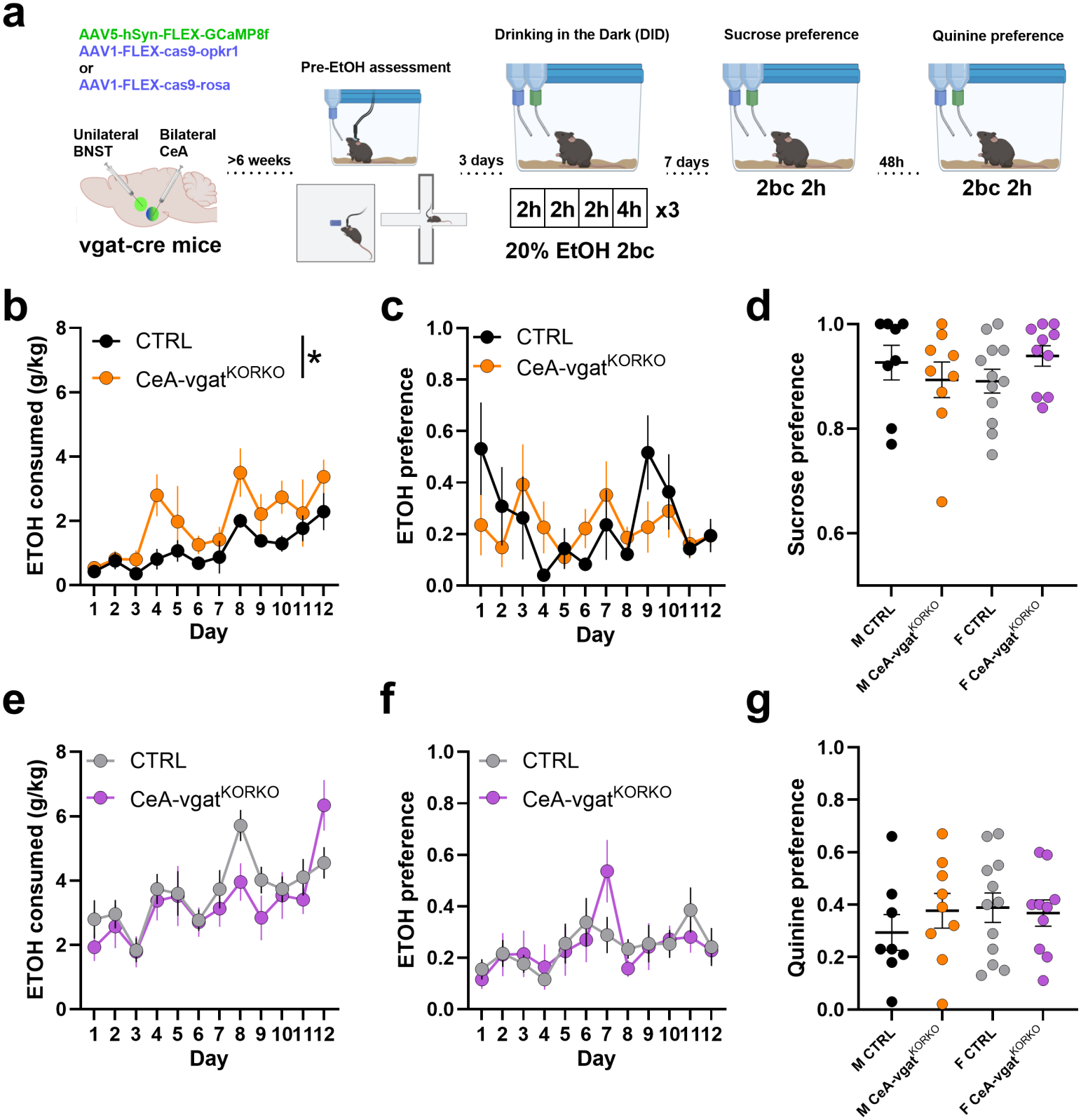
Assessment of binge alcohol drinking and preference for sucrose or quinine. (a) Experimental timeline. Male and female vgat-Cre mice (17 male, 22 female) received bilateral central nucleus of the amygdala (CeA) infusions of a Cre-dependent CRISPR/cas9 construct targeting *Oprk1* (CeA-vgat^KORKO^) or Rosa as a control (CTRL) in addition Cre-dependent GCaMP8f with fiber photometry implants in the CeA and bed nucleus of the stria terminalis (BNST). They then underwent a suite of behavioral assays (detailed in prior figures) followed by three weeks of Drinking in the Dark (DID). The mice were then assessed for 1% sucrose and 100 μM quinine preference relative to tap water on separate days. (b) Male EtOH consumption (g/kg) and (c) male ETOH preference across during DID. (d) Sucrose preference during a 2 h test. (e) Female EtOH consumption (g/kg) and (f) ETOH preference across during DID. (g) Quinine preference during a 2 h test. Data shown as mean +/-SEM. *significant effect of virus.

## Discussion

A large body of work has identified the extended amygdala as a potential site of action for KOR modulation of anxiety-like behavior and alcohol consumption. The present study builds on existing work by demonstrating that the effects of CeA KOR deletion on alcohol consumption are cell-type-dependent. Whereas pan-neuronal deletion of *Oprk1* from the CeA leads to reduced alcohol consumption, deletion of *Oprk1* from CeA vGat neurons produces increased alcohol consumption in males. Moreover, deletion of *Oprk1* from CeA vGat neurons leads to changes in neuronal dynamics in the BNST and CeA during rewarding and avoidance behavior, respectively.

Our previous work using an AAV expressing Cre under the CaMKII promoter demonstrated that KOR deletion from the CeA led to a sex-specific reduction in alcohol consumption in males^24^. One potential limitation of this work was that CaMKII is expressed only in a subpopulation of neurons in the CeA, restricting the extent of KOR deletion. To address this potential confound, we used a dual-virus approach, combining an AAV encoding a Cre-dependent *Oprk1* CRISPR vector with an AAV expressing Cre under the human synapsin (hSyn) promoter. The hSyn promoter drives neuronal expression across multiple subtypes of neurons, allowing more widespread targeting. This dual-virus approach led to a suppression of alcohol consumption similar to that observed previously. This finding is consistent with data demonstrating that KOR antagonists can suppress binge alcohol consumption when infused into the CeA^25^.

Another potential caveat of our previous work, as well as the present dual-virus experiment, is that the Cre-expressing virus could diffuse into adjacent structures that also express *Oprk1*, most notably the BLA. To minimize potential viral expression in BLA, which is predominantly glutamatergic, we delivered the *Oprk1* CRISPR vector into the CeA of vGAT-Cre mice. This approach restricts Cre expression to GABAergic cells, which comprise the majority of CeA neurons but are relatively sparse in the BLA. Surprisingly, this manipulation increased alcohol drinking in male mice, with no effect in females. This finding raises the possibility that the previously observed reduction in alcohol consumption following pan-neuronal KOR deletion was partially driven by KOR deletion from BLA neurons, as KOR-expressing cells in this region can also regulate alcohol drinking^26^. However, an important difference between the hsyn-driven and vgat-specific KOR knockdown experiments is the strain of mouse used (C57BL/6J versus vGAT-Cre, respectively). Notably, control vGAT-Cre mice drank substantially less alcohol than control C57BL/6J mice, raising the possibility that baseline alcohol consumption influences the effects of KOR deletion. This possibility is consistent with the broader literature examining KOR antagonists on alcohol consumption. Although most studies have found that KOR antagonists suppress high-level alcohol consumption, one study in rats found that KOR antagonists can increase low-level alcohol consumption^27^. Further, a recent study from the Barson lab found that infusion of a KOR antagonist into the rostral shell of the nucleus accumbens promotes drinking^28^. This finding is particularly interesting given that projections from the CeA to the nucleus accumbens also play a role in alcohol drinking^29^. Nevertheless, strain-dependent differences in baseline consumption represent a limitation of the present study.

Another advantage of the CRISPR-based approach was that it enabled us to evaluate the impact of *Oprk1* deletion on neuronal dynamics in the CeA and BNST during behavior. When we examined calcium activity during consumption across a range of liquids, we observed increases in activity that were time-locked to consumption, consistent with our previous study^24^. However, the increase in BNST activity during consumption bouts in CeA-vgat^KORKO^ mice was reduced compared to that in control mice. In light of our previous data demonstrating that dynorphin neurons in both the CeA and BNST are engaged during fluid consumption, this finding suggests that endogenous dynorphin release during drinking bouts is sufficient to drive activation of presynaptic KORs on CeA inputs to the BNST. As KORs normally suppress GABA release onto BNST neurons, deletion of these receptors would be expected to increase GABA release and subsequently reduce BNST activity. If we consider the model in which KOR recruitment is permissive for high-level alcohol drinking, these findings suggest that removing KOR puts a brake on a consumption circuit emanating from the BNST, such as outputs to the LH or VTA^30,31^. However, drinking was relatively low in this experiment, suggesting that behavioral effects mediated by other circuits, such as CeA projections to NAc, may predominate under these conditions.

In contrast to these effects on calcium dynamics during appetitive behaviors, KOR deletion had divergent effects on neuronal activity during behaviors that were more stress-sensitive, such as the EPM and NSF. During these tests, we observed a suppression of calcium activity in the CeA in CeA-vgat^KORKO^ mice. This finding supports a model in which KORs locally regulate GABA release in the CeA^29^, with deletion of *Oprk1* resulting in enhanced GABA release from Oprk1-expressing neurons onto non-Oprk1-expressing cells. This local enhancement of GABA release may alter the engagement of distinct CeA outputs. In keeping with this possibility, GABA release from CeA Oprk1 neurons that project to the BNST may also be enhanced. Taken together, these findings suggest that KOR on the same neurons may be differentially engaged depending on the behavioral context.

Despite an overall suppression of CeA activity during the EPM and NSF, we detected minimal effects of CeA-VGAT *Oprk1* deletion on behavior in these assays. In the EPM, CeA-vgat^KORKO^ mice showed an increase in the maximum distance traveled into the open arm, suggesting Oprk1 in the CeA may influence anxiety-like behavior or exploration. This finding contrasts with Baird et al., where Cre-dependent Oprk1 deletion from the CeA increased anxiety-like behavior in the EPM^32^. Several differences between studies may explain these discrepancies, including cell-type specificity, possible differences in efficacy or subregion localization of Oprk1 deletion, and housing conditions (group-housed in Baird vs singly housed for drinking in our study). In our previous work, Cre-dependent Oprk1 deletion from the CeA had no effect on baseline or post-DiD anxiety-like behavior in the EPM, but extent of open arm exploration was not examined. Here we performed behavioral assessments at baseline to avoid confounding effects of differential alcohol exposure on behavioral outcomes, as all mice in our study underwent DiD and we lacked water controls.

The sex-selective effect of *Oprk1* deletion on alcohol consumption is consistent with our previous studies using genetic approaches. However, these findings differ from previous observations by the Becker laboratory using pharmacological approaches to manipulate KOR signaling. This is an important consideration for the development of KOR modulators as potential therapeutics for alcohol use disorder.

## Acknowledgements

This work was supported by NIH U01AA020911 (TK), P30DA048735 (LZ), T32AA007573 (JLR), K01AA032874 (AVR) and the Bowles Center for Alcohol Studies. In addition, we thank Ella Kirwan and Selena Schattauer for technical support.

