## Supplemental for "Kappa opioid receptor knockdown in CeA alters binge drinking and calcium dynamics in a cell-type-dependent manner"

### Supplemental Data

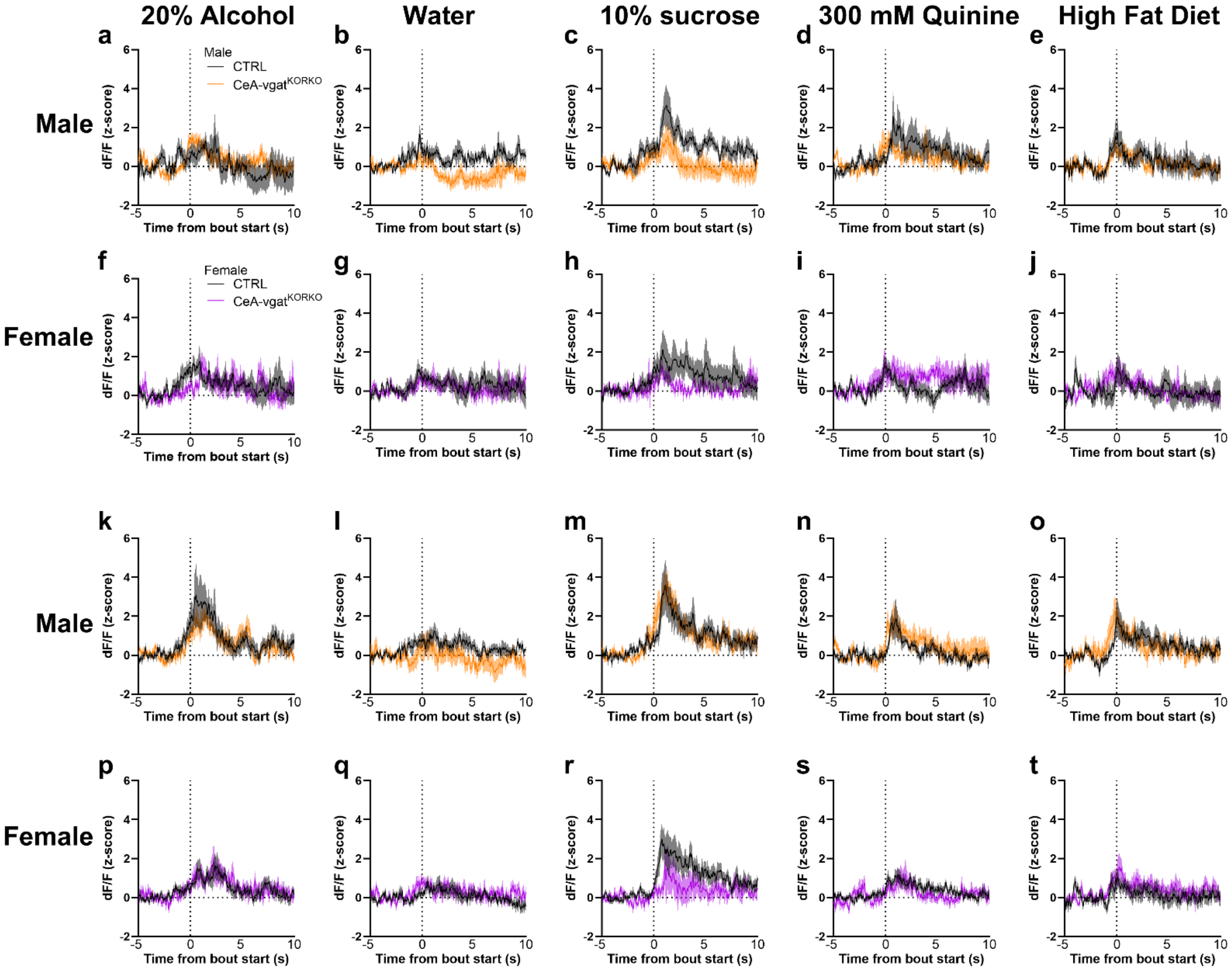



Supplemental Figure 1. BNST and CeA dynamics aligned to beginning of consummatory behaviors broken down by sex. BNST calcium signal response to 20% Alcohol, Water, 10% sucrose, 300 mM quinine, high fat diet in male (a-e) and female (f-g) mice. CeA calcium signal response in male (k-o) and female (p-t) mice. Data are shown as mean +/- SEM. Statistical analyses are reported in the Results section.

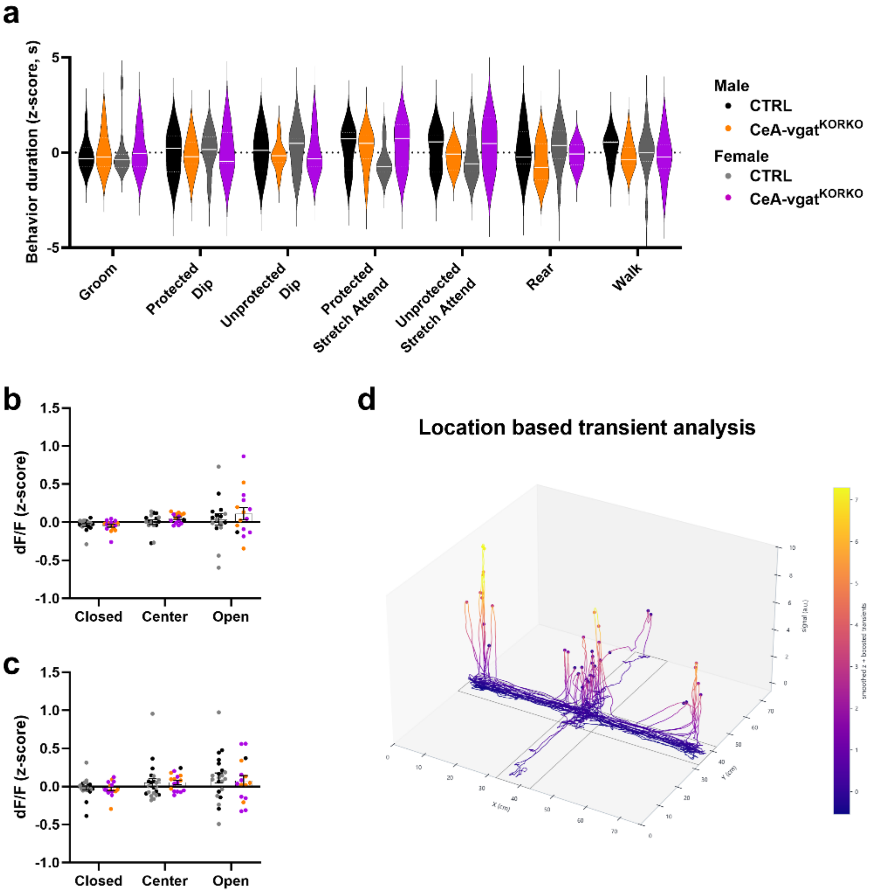


Supplemental Figure 2. Behavioral and photometry analysis of the elevated plus maze (EPM) test. (a) Duration of EPM behaviors including groom, protected dip, unprotected dip, protected stretch attend, unprotected stretch attend, rear, walk (data shown as z-scored duration). There were no significant effects of sex or CeA-vgat$^{KORKO}$ on behavioral responses in EPM (3-way ANOVA, all sex and virus main and interaction effects, $p > 0.05$). (b) Average BNST z-score by zone of the EPM (3-way ANOVA, all sex and virus main and interaction effects, $p > 0.05$). (c) Average CeA z-score by zone of the EPM (3-way ANOVA, all sex and virus main and interaction effects, $p > 0.05$). (d) Representative plot of BNST signal in 2D space of the EPM with calcium transients amplified threefold for visual clarity.

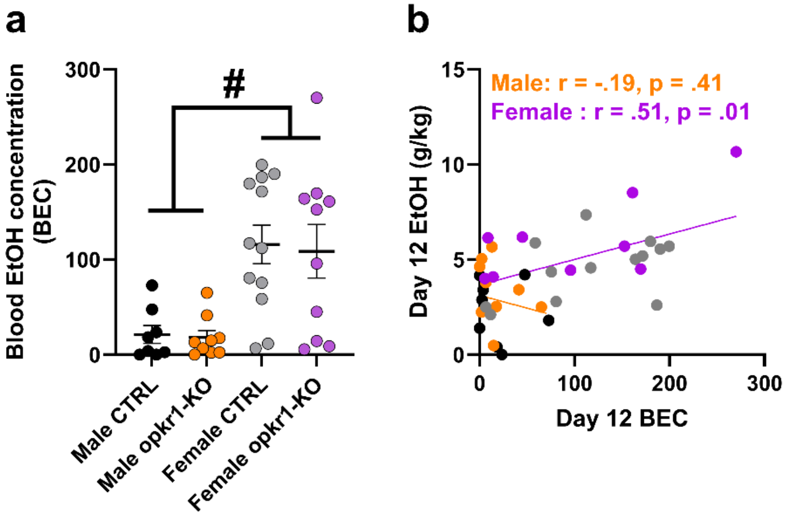


Supplemental figure 3. Blood EtOH concentration taken immediately following the final day of drinking does not correlate with EtOH consumption in males suggesting front loading drinking behavior. (a) Blood EtOH after day 12 of DID. There was no effect of CeA-$vgat^{KORKO}$ on BEC and females had higher BEC than males (2-way ANOVA, effect of sex, $F(1,35) = 21.46$, $p < 0.001$, virus main and interaction effects $p > 0.05$). (b) Correlational analysis of BEC and EtOH consumed during the last day of DID. There was no correlation between BEC and EtOH consumed in males (Pearson correlation, $r = -0.19$, $p = 0.47$), possibly suggesting the mice are front loading their EtOH consumption. In contrast, female BEC values correlated with EtOH consumed ($r = 0.52$, $p = 0.01$). Data shown as mean +/- SEM. [#]significant effect of sex.
